# Investigating vesicular dynamics in cytotoxic T lymphocytes using lattice-light sheet microscopy

**DOI:** 10.64898/2026.12.19.775468

**Authors:** Neha Shamsudheen, Priyobrata Biswas, Aheria Dey, Sudha Kumari

## Abstract

Precise intracellular trafficking is essential for cell-mediated immunity. Cytotoxic T lymphocytes (CTLs) rely on vesicular trafficking and exocytosis to achieve proper polarization and effector function. Despite extensive characterization of the molecular machinery underlying polarized secretion, the regulation of the biophysical parameters underlying vesicle mobility remains poorly characterized. Here, to track individual vesicular events with minimal phototoxicity in activated CTLs, we used lattice light sheet imaging. We find that vesicular dynamics in CTLs follow a stereotyped motility program, sustained regardless of size or actin cytoskeletal integrity of the cell. Furthermore, the directional motion of the vesicles requires healthy cholesterol homeostasis, which also regulates subsequent vesicular release and degranulation. These results indicate that vesicular motility and exocytosis are coupled via membrane cholesterol in CTLs and raise the possibility of manipulating membrane cholesterol for tuning degranulation in immunotherapies targeted at CTLs.

## Introduction

CD8^+^ T cells play an indispensable role in adaptive immunity. Upon activation in an appropriate cytokine environment, they differentiate into cytotoxic T lymphocytes (CTLs), which directly recognize and kill infected or cancerous cells. CTL activation occurs through highly organized sites on the interface of the T cell and the antigen-presenting cell (APC), termed the immunological synapse (IS) (Dustin and Long 2010). Recognition of a cognate antigenic peptide– MHC class I complex at the IS drives naïve CD8^+^ T cell activation, clonal expansion, and differentiation into effector CTLs capable of directed cytotoxicity (Parish and Kaech 2009). CTL development and differentiation rely on vesicular trafficking processes that function as key immune regulatory pathways. For example, continuous recycling of immunoreceptors such as TCRs and adaptors such as LCK and LAT through vesicular endomembrane pathways regulates efficient activation and signal transduction at the IS. Vesicular secretion of effector cytokines such as interleukins and IFN-γ drives autocrine and paracrine signaling to support T cell clonal expansion and maturation (Finetti et al. 2017; Lou et al. 2016; Martín-Cófreces et al. 2026). Mature CTLs kill target cells primarily via vesicular degranulation and targeted secretion of cytotoxic proteins such as perforin and granzymes to lyse target cells (Dustin and Long 2010; Barry and Bleackley 2002) (Figure 1 A). During CTL differentiation, the lytic granules arise through the stepwise loading of cytotoxic effectors—acquiring granzyme B early, followed by granzyme A and perforin—into LAMP1^+^ lysosomes which are then selectively used for sustained exocytosis capacity (Sanchez-Ruiz et al. 2011). Thus, vesicular trafficking and exocytosis are some of the key processes enabling CTL effector function.

**Figure 1.**
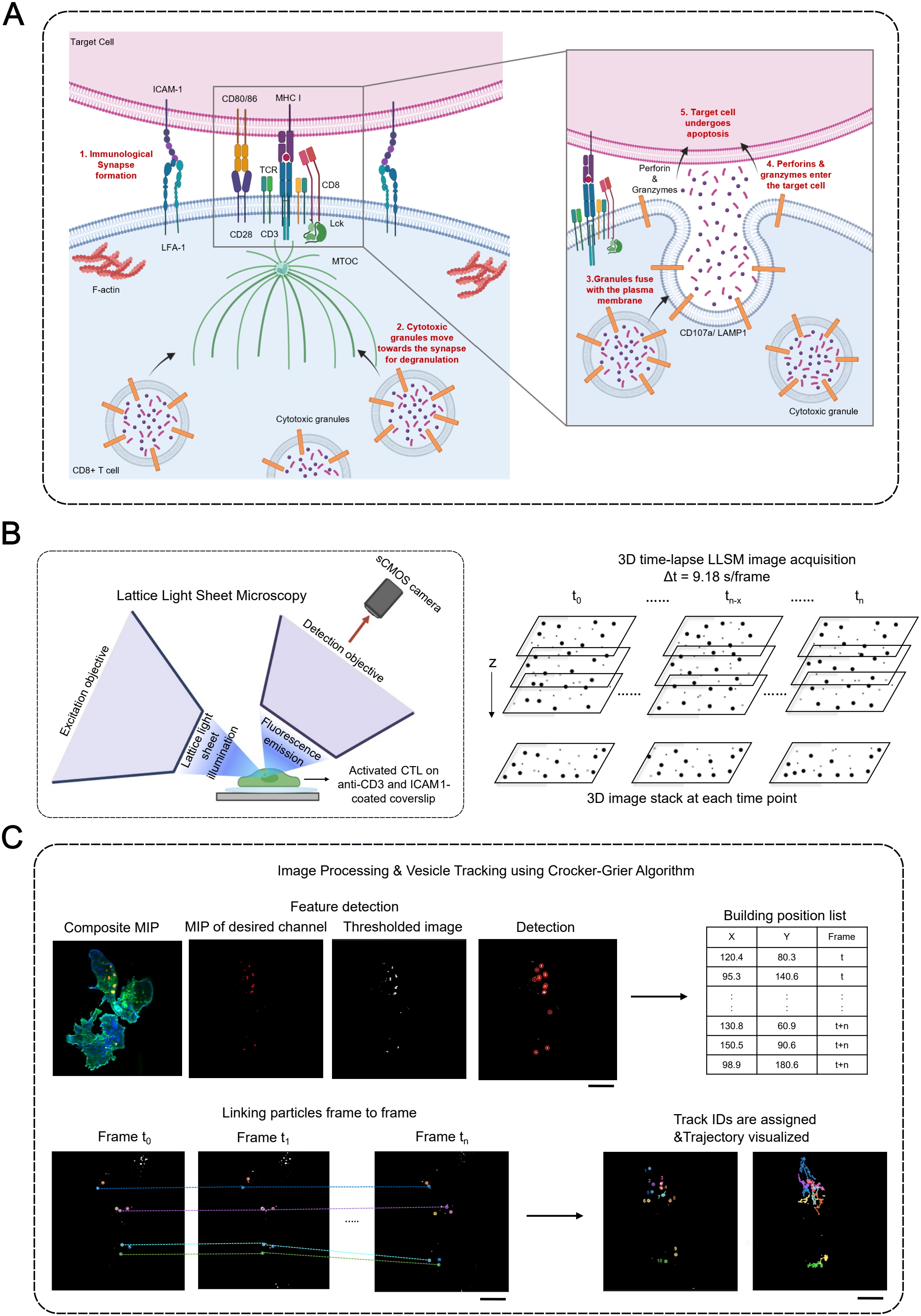
Endomembrane imaging and tracking workflow in murine cytotoxic T cells. (A) Schematic illustration of the current paradigm of cytotoxic T-lymphocyte (CTL)-mediated target cell killing at the immunological synapse. Activation of CTLs through TCR-MHC interactions induces degranulation, resulting in the release of perforin and granzymes towards the target cell and transient surface exposure of CD107a/LAMP1. Perforin forms pores in the target cell, allowing entry of granzymes, which then trigger target cell apoptosis. (B) Workflow for LLSM imaging and automated particle tracking of LAMP1-labelled vesicles. Activated CTL were imaged on anti-CD3 (145-2C11) (BIOXCELL, #BE0001-1) and ICAM1 extracellular domain-coated coverslips using lattice light-sheet microscopy (LLSM) at 37°C. The 3D image stacks of cells were acquired sequentially over time at Δt = 9.18 s per frame. For vesicle tracking, maximum-intensity projections (MIPs) of the images were generated from the 3D image stacks, and the LAMP1-labelled channel was processed. Images were thresholded to identify individual vesicles, followed by particle detection and determination of particle centroid positions. Detected vesicles were linked across consecutive frames using the Crocker-Grier tracking algorithm implemented in MATLAB, generating particle position lists from which track IDs were assigned for reconstruction and visualization of individual vesicle trajectories (Scale bar = 10 µm).

The trafficking of cytotoxic granules is known to be closely coupled to the microtubule cytoskeleton. Following target recognition, the Microtubule Organizing Center (MTOC) polarizes to the IS, repositioning the microtubule network toward the “secretory domain” (Jane C. Stinchcombe et al. 2006) at the IS. Cytotoxic granules are bidirectionally transported along microtubules by motor proteins: dyneins facilitate their initial convergence towards the microtubule “minus” end towards the polarized MTOC at the pericentrosomal region proximal to the IS, whereas kinesins can drive subsequent “plus end” delivery to the secretory domain at the synaptic interface (Jane C. Stinchcombe et al. 2006; Kabanova et al. 2018; Burkhardt et al. 1993; Kurowska et al. 2012). However, the role of MTOC polarization in granule secretion is somewhat more complex than simply directing granules toward the IS. <u>Bertrand et al. 2013</u> demonstrated that an initial wave of lytic granule secretion can precede complete MTOC polarization at the synapse, and a significant level of degranulation and target killing by CTLs can occur even in the absence of detectable MTOC synaptic recruitment. Indeed, earlier work showed that localized diacylglycerol (DAG) signaling drives dynein-mediated MTOC repositioning toward the synapse (Quann et al. 2009). These findings suggest that while MTOC polarization may enhance the precision and sustained efficiency of granule delivery, it may not be the dominant mechanism for vesicular motion and degranulation. This raises the possibility that additional regulators such as the actin cytoskeleton and membrane lipid composition help govern cytotoxic granule behavior prior to fusion, motivating their systematic investigation.

The actin cytoskeleton plays a crucial role at the IS and has been implicated in vesicle positioning and secretion across many secretory cell types. In some secretory cells, the actin cortex controls vesicle access to fusion sites, and two biophysical models have been proposed to explain this regulation. The barrier model holds that cortical F-actin forms a physical barrier limiting vesicle docking until it is locally disassembled or oscillates to permit exocytosis, as observed in chromaffin cells and mast cells(Gutiérrez and Villanueva 2018; Wollman and Meyer 2012). The carrier model, by contrast, proposes that actin actively facilitates vesicle transport through myosin motors (DePina and Langford 1999). In T cell synapse actin clearance from the central supramolecular activation cluster (cSMAC) operates at a larger spatial scale, where it concentrates at the peripheral supramolecular activation cluster (pSMAC) forming a distinct actin ring (Bunnell et al. 2001; J. C. Stinchcombe et al. 2001). In CTLs, a third set of observations highlights that dynamic actin remodeling at the IS—particularly transient net actin clearance from the cSMAC followed by cortical recovery—rather than steady-state actin localization, enables productive granule secretion <u>(Ritter et al. 2013, 2015, 2017)</u>. Superresolution imaging revealed that cortical F-actin redistributes into a dense peripheral ring, where Wiskott-Aldrich syndrome protein (WASP)-mediated actin remodeling regulates the density of individual LFA-1 clusters and promotes the assembly of a peripheral LFA-1 nanocluster belt that frames the secretory domain (Houmadi et al. 2018). Within the synaptic interface, distinct actin networks regulate the process of exocytosis. Lytic granule fusion occurs at localized F-actin-depleted pockets at the base of interfacial WASP- and Arp2/3 complex-dependent F-actin protrusions and within mechanically active, talin-coupled LFA-1/ICAM-1 integrin domains (Wang et al. 2022; Tamzalit et al. 2019). Furthermore, lytic granule secretion is spatio-temporally coordinated with regions of optimized actomyosin-mediated force generation, thereby biophysically potentiating degranulation (Basu et al. 2016). Together, these observations motivate systematic monitoring of actin architectures and dynamics to further resolve the contribution of cytoskeletal organization to granule translocation and fusion prior to exocytosis.

Membrane lipid composition plays an important role in T cell activation and effector function. Cholesterol is a crucial lipid constituent of the plasma membrane and lipid rafts, essential for normal cellular function (Larbi et al. 2004). Inhibition of sterol synthesis substantially reduces CTL clonal proliferation and cytotoxicity (Heiniger et al. 1985), implying a broad influence of cholesterol on CTL biology. Cholesterol also promotes receptor clustering and lipid raft formation, augmenting TCR signaling (Pathan-Chhatbar et al. 2021). Inhibition of cholesterol esterification in CD8^+^ T cells increases membrane cholesterol and enhances TCR clustering, boosting anti-tumor effector functions and proliferation (W. Yang et al. 2016a). These observations suggest that cholesterol distribution, in addition to the total cellular cholesterol content, could contribute to T cell function. Nevertheless, despite extensive investigations of cholesterol’s roles in CTL biology, its contribution to intracellular vesicular dynamics and how alterations in membrane cholesterol or actin organization influence vesicle motility, fusion, and cargo release remain poorly characterized.

Imaging vesicular dynamics in live cells often relies on high-intensity laser illumination, which generates reactive oxygen species (ROS) that cross-link intracellular proteins and nucleic acids, causing photostiffening and phototoxicity that preclude long-term motility imaging with conventional microscopy (Gonzalez et al. 2025). Lattice light-sheet microscopy (LLSM) overcomes these limitations by confining excitation to an ultrathin optical lattice, minimizing out-of-focus illumination and reducing peak illumination intensity relative to conventional confocal and widefield approaches (Chen et al. 2014), thereby enabling sustained 3D fluorescence imaging under near-physiological conditions. LLSM has previously been applied to study actin remodeling dynamics (Kumari et al. 2020b) as well as granule secretion and centrosome polarization in primary T cells (Ritter et al. 2015). Here, we employed LLSM to image and individually track actin, membrane, and endo-lysosomal vesicles labeled with fluorescent probes in activated CTLs. Vesicular trajectories were analyzed across multiple quantitative measures of motility, diffusion, and directionality to characterize the intrinsic vesicular motility program of CTLs and determine how perturbations of actin cytoskeletal integrity and membrane cholesterol homeostasis alter it. Together, the analyses reveal the pre-degranulation vesicular dynamics and its relationship to vesicle release and bulk degranulation, identifying membrane cholesterol as a key biophysical regulator influencing both intracellular vesicular motility and exocytosis.

## Results

### LLSM-based characterization of vesicular dynamics in pre-degranulation CTLs

To assess vesicular motility before degranulation during CTL activation, we formed immunological synapses by incubating murine CTLs on glass coverslips coated with ICAM-1 and the anti-CD3ε antibody clone 2C11, as previously described (Mandal et al. 2023). Acidic endo-lysosomal compartments were labeled with LysoTracker Deep Red, and coverslip-CTL conjugates were imaged by LLSM under activating conditions (Figure 1B). Individual vesicles were tracked using an automated particle tracking pipeline based on the Crocker–Grier algorithm (Crocker and Grier 1996), which detects vesicle signals from background noise and links them across frames to generate single-vesicle trajectories even in moderately dense particle fields (Figure 1C; see Methods). From these trajectories, basic motility parameters — including total distance traveled, net displacement, average speed, and average velocity — were calculated over an imaging period of approximately 4 minutes (Figures 2A, 2B).

**Figure 2.**
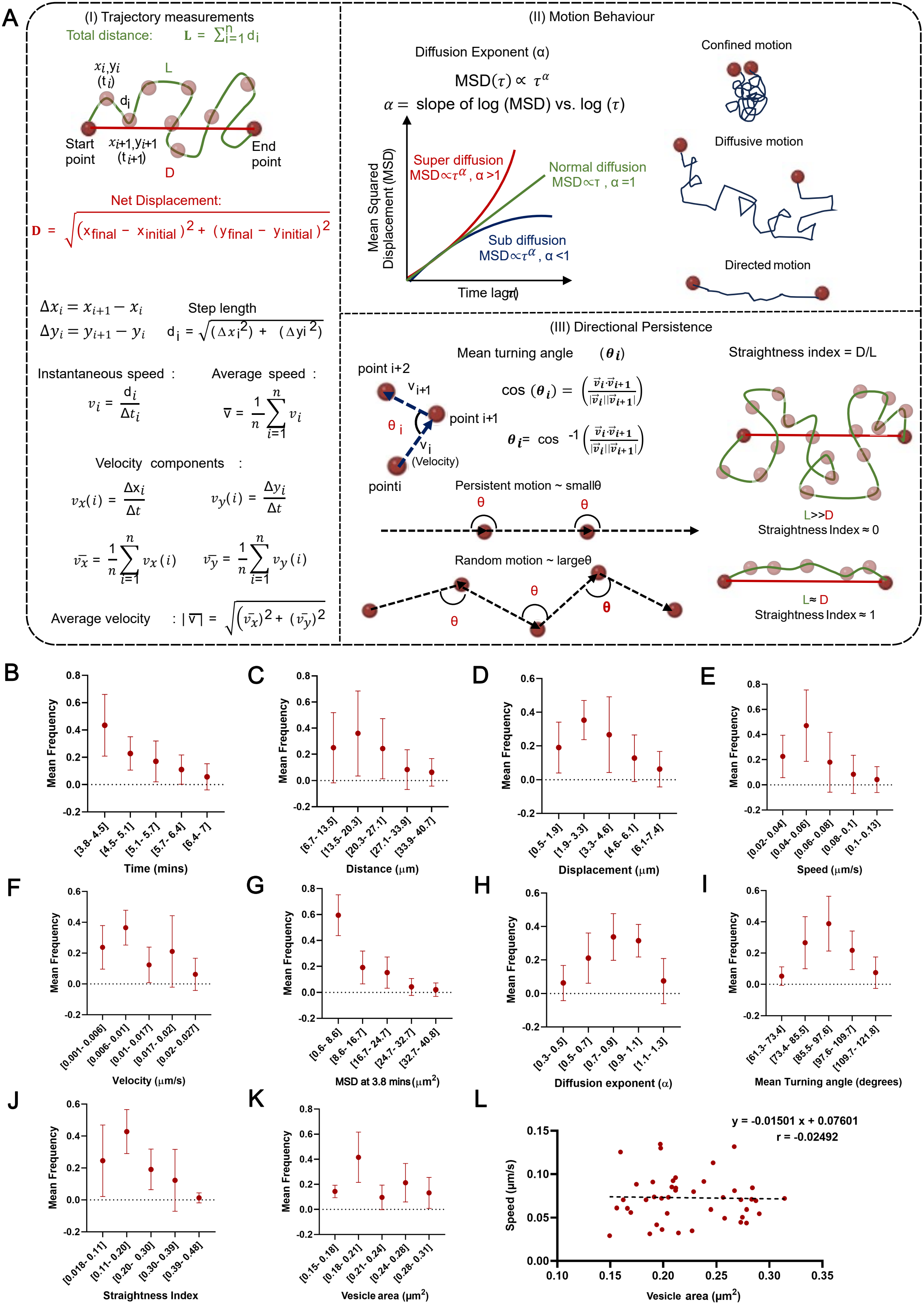
Quantitative analysis and baseline characterization of vesicular dynamics in activated CTLs. (A) Schematic illustrating the parameters used for quantifying and characterizing the behavior and motion of LAMP1-labelled vesicles. (I) Trajectory measurements: include total distance traveled (L), net displacement (D), step length (d_i_), instantaneous and average speed, and velocity components calculated from the x-y coordinates of the vesicular events tracked over successive time intervals. (II) Motion behavior: Motion was characterized using the diffusion exponent (α), based on the relationship between mean squared displacement (MSD) and lag-time (τ). Values of α < 1, α = 1, and α > 1 indicate sub-diffusive, normal, and super-diffusive motion, respectively. Hypothetical trajectory pattern types are shown for confined, diffusive, and directed motions. (III) Directional persistence was assessed using the mean turning angle and the straightness index of the vesicular trajectories. The mean turning angle (θ) was calculated between successive velocity vectors, with smaller angles showing more persistent directional movement and larger angles showing more reorientation. The straightness index was calculated as the ratio of net displacement to total distance (D/L), with values approaching 1 indicating straighter trajectories and values approaching 0 indicating less directed trajectories. (B–K) Frequency distributions of motility parameters measured from CTLs, including (B) track duration, (C) total distance travelled, (D) net displacement, (E) average speed, (F) average velocity, (G) mean squared displacement (MSD) at 3.8 min, (H) diffusion exponent (α), (I) mean turning angle, (J) straightness index, and (K) vesicle area. For each parameter, the distribution was calculated using common bin boundaries across image fields. Track counts within each bin were normalized to the total number of tracks in the respective image field, and the resulting relative frequencies were averaged across image fields. Data are presented as mean relative frequency ± SD. (L) Relationship between vesicle area and speed. Each point represents a tracked vesicle, and the dashed line represents the linear regression fit. The correlation between vesicle area and speed was assessed by Pearson correlation (r = −0.2492)

Even in vesicular tracks from control wild-type CTLs, motility parameters showed considerable heterogeneity, with significant variation in distance covered (Figure 2C), net displacement (Figure 2D), speed (Figure 2E), and velocity (Figure 2F), reflecting the inherent stochasticity of vesicular dynamics. Over the track duration, distance covered peaked at approximately 13.5–20.3 μm (Figure 2C), while net displacement in the majority of trajectories was approximately 2–3 μm (Figure 2D), and vesicle speed peaked at 0.04–0.06 μm/sec (Figure 2E). These values are consistent with published literature: LysoTracker-stained acidic vesicles in CTLs attain mean velocities below 0.08 μm/sec before and at lytic contact (Wen et al. 2022). Vesicular velocity was highly variable across trajectories, with no distinct frequency peak, likely reflecting variable directionality (Figure 2F).

To further characterize the nature of vesicular motion, mean-squared displacement (MSD) was calculated to assess diffusion kinetics and the spatial exploration of vesicles over the imaging period (Figure 2G). The majority of tracks (∼59.6%) showed MSD values in the range of 0.6–8.6 μm² over 3.8 minutes of motion, consistent with reports of endosomal dynamics in eukaryotic cells (Korabel et al. 2023). MSD curves were fitted to a power-law anomalous diffusion model (MSD ∝ τᵅ; see Methods) to extract the diffusion exponent α, where α < 1 indicates subdiffusion, α = 1 indicates pure Brownian diffusion, and α = 2 indicates ballistic or directed transport (Figure 2H). The diffusion exponent ranged from 0.7 to 1.1 for the majority of individual tracks (∼65.4%), spanning subdiffusive to diffusive regimes with values clustering near α = 1, consistent with predominantly diffusive vesicular motion. Note that while individual track α values extend slightly above 1, condition-level mean α values remained at or below 1 across all experimental conditions, indicating that the population-level character of motion is subdiffusive to diffusive.

We next assessed the directional characteristics of vesicular motion using the mean turning angle and straightness index (Figure 2A-III). The mean turning angle describes the average angular change between successive trajectory steps: values near 0° indicate persistent forward motion consistent with directed transport, values near 90° indicate uncorrelated angular steps consistent with diffusive motion, and values near 180° indicate anti-persistent back-and-forth motion (Figure 2I). The mean turning angle was distributed around 85–95°, indicating predominantly uncorrelated angular steps. The straightness index — defined as the ratio of net displacement to total path length, where values approaching 1 indicate straight directed motion and values near 0 indicate tortuous paths — ranged between 0.11 and 0.20 across the majority of tracks (Figure 2J), indicating low directional persistence and high path tortuosity. Together, these data indicate that CTL vesicles at the pre-degranulation state follow predominantly diffusive, tortuous trajectories rather than persistently directed paths, consistent with a motility program shaped by regulators beyond microtubule-associated motor proteins alone.

In purely passive diffusion systems, vesicle motility is expected to scale inversely with size — larger vesicles experience greater hydrodynamic drag and diffuse more slowly, as described by the Stokes-Einstein relation and observed for lysosomes in epithelial cells (Bandyopadhyay et al. 2014). If CTL vesicle motility were governed primarily by passive diffusion, one would therefore expect a negative correlation between vesicle size and speed. Pearson correlation analysis revealed no significant linear relationship between vesicle area and average speed (r = −0.025; Figure 2K, L), indicating that vesicle size does not predict motility in CTLs. This decoupling of size and speed is inconsistent with purely passive diffusion and suggests that additional molecular mechanisms beyond passive biophysical constraints contribute to diffusive and subdiffusive vesicle motility in CTLs.

### Cytoskeletal and cholesterol perturbations differentially affect vesicular dynamics

Given that CTL vesicle motility is decoupled from vesicle size and displays a predominantly diffusive character, we next sought to explore the molecular regulators governing this motility program by systematically perturbing the actin cytoskeleton and membrane cholesterol homeostasis. Actin organization was perturbed using CK666, an inhibitor of Arp2/3 complex-mediated branched actin nucleation (Nolen et al. 2009); SMIFH2, which inhibits formin-dependent actin assembly (Rizvi et al. 2009); and WASP knockout, which disrupts a key regulator of Arp2/3-dependent actin polymerization (Pollitt and Insall 2009). Membrane cholesterol was perturbed using methyl-β-cyclodextrin (MβCD), which acutely extracts cholesterol from the plasma membrane, and U18666A, which blocks cholesterol export from late endosomes and lysosomes by inhibiting NPC1, promoting intracellular cholesterol accumulation in lysosomal compartments including lysosome-related organelles such as cytotoxic granules (Zidovetzki and Levitan 2007; Lu et al. 2015; Peters et al. 1991; Raposo et al. 2007)(Figure 3A). We tracked endo-lysosomal vesicles in CTLs across DMSO (control), actin-perturbed (CK666, SMIFH2, and WASP KO), and cholesterol-perturbed (MβCD and U18666A) conditions (Figure 1D, 3A) (Videos 1–6). Vesicle area was similar across all conditions (Supplementary Figure 1 A, B, H), and none of the perturbations showed any meaningful correlation between vesicle size and motility (SMIFH2 r = 0.365, WASP KO r = 0.059, CK666 r = 0.023, MβCD r = 0.166, U18666A r = −0.288) (Supplementary Figure 1C–G), except for a weak positive trend under SMIFH2 treatment that warrants further investigation.

**Figure 3:**
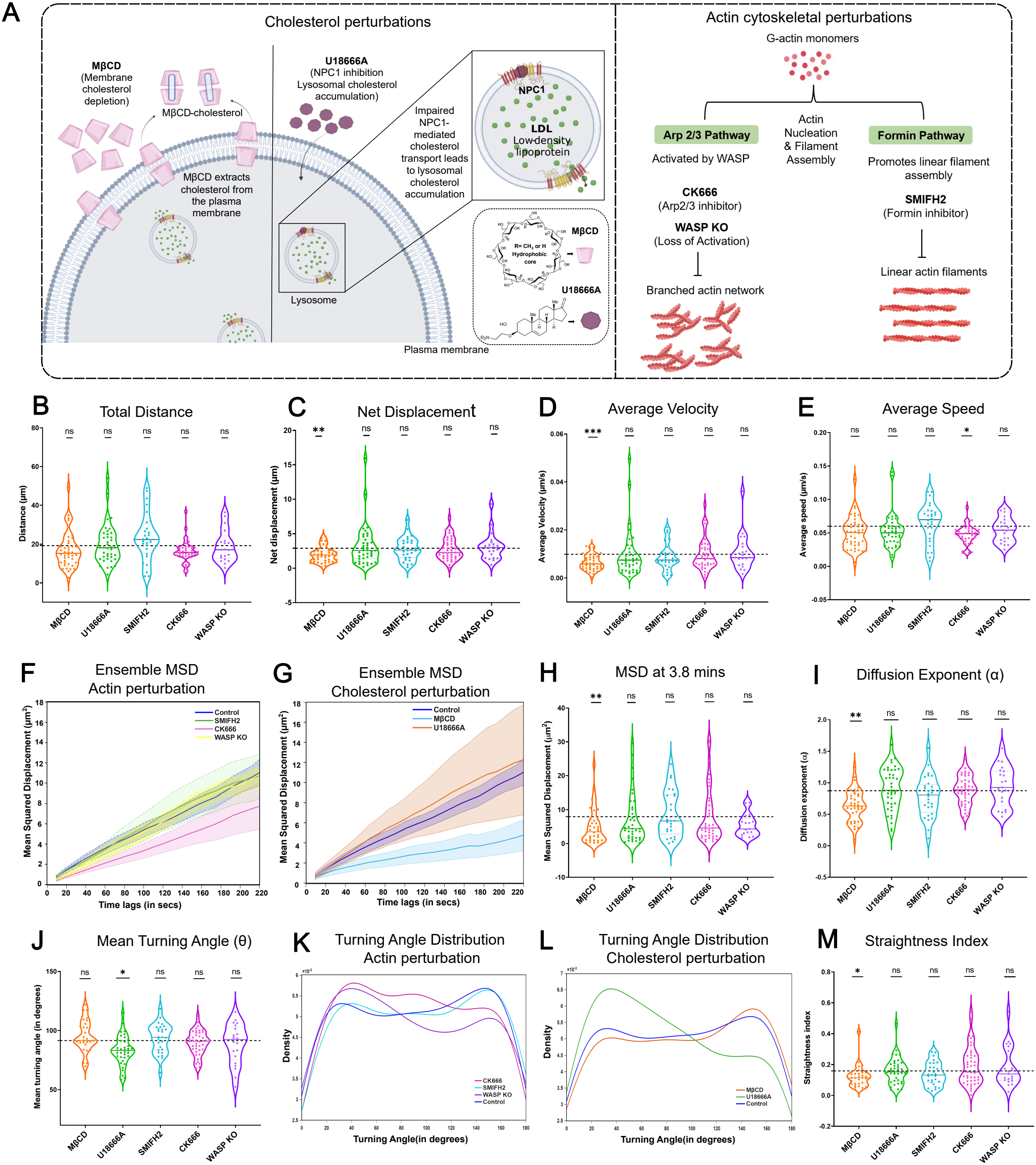
Cholesterol and actin cytoskeletal perturbations differentially regulate vesicular dynamics. (A) Schematic illustration of experimental perturbations. Cholesterol perturbation was introduced either by using methyl-β-cyclodextrin (MβCD), which extracts cholesterol from the plasma membrane, or by stimulating intracellular cholesterol accumulation using U18666A through inhibition of NPC1-mediated lysosomal cholesterol transport (left panel). Actin cytoskeletal organization was perturbed using CK666 to inhibit Arp2/3-mediated branched actin polymerization, SMIFH2 to inhibit formin-mediated linear actin polymerization, and knockout of Wiskott-Aldrich Syndrome Protein (WASP). (B–M) Plots showing distributions of CTLs following cholesterol and actin perturbations, where for the violin plots the control baseline is demarcated by a dotted line (---); includes (B) Total distance travelled, (C) Net displacement, (D) Average velocity, (E) Average speed, (F) Ensemble MSD of actin perturbed conditions (Solid lines represent the mean, and shaded regions indicate the SEM), (G) Ensemble MSD of cholesterol perturbed conditions (Solid lines represent the mean, and shaded regions indicate the SEM), (H) MSD at 3.8 mins, (I) Diffusion exponent (α), (J) Mean turning angle, (K) Turning angle distribution of actin perturbed conditions, (L) Turning angle distribution of cholesterol perturbed conditions (L) Straightness index. Statistical significance was determined using the Kruskal–Wallis test followed by Dunn’s multiple-comparison test. (* p-value < 0.05; ** p-value < 0.01; *** p-value < 0.001)

Total distance traveled per vesicle did not differ significantly across any condition relative to control (Control = 19.66 ± 1.02 μm, MβCD = 17.05 ± 1.42 μm [p = 0.245], U18666A = 19.65 ± 1.59 μm [p > 0.999], CK666 = 16.18 ± 0.82 μm [p = 0.233], SMIFH2 = 23.52 ± 2.26 μm [p = 0.811], WASP KO = 19.02 ± 1.73 μm [p > 0.999]) (Figure 3B). By contrast, net displacement and average velocity were significantly reduced in MβCD-treated cells (Net displacement: Control = 3.18 ± 0.23 μm, MβCD = 1.97 ± 0.17 μm [p = 0.0014]; Average velocity: Control = 0.0115 ± 0.0009 μm/sec, MβCD = 0.0064 ± 0.0005 μm/sec [p = 0.0002]), while total path length was preserved. This combination — reduced net displacement and velocity alongside unchanged total distance — indicates that MβCD treatment increases vesicle path tortuosity, likely causing restricted spatial exploration, rather than globally suppressing motility. No other condition produced a significant change in net displacement or average velocity (Figure 3C, D). CK666 treatment produced a significant ∼21% reduction in average speed (Control = 0.0610 ± 0.0032 μm/sec, CK666 = 0.0479 ± 0.0020 μm/sec [p = 0.026]); all other conditions did not differ significantly from control (Figure 3E).

To determine whether cytoskeletal and cholesterol perturbations alter the fundamental nature of vesicle motion, we analyzed MSD curves across all conditions. MSD curves remained approximately linear across all conditions, consistent with the preservation of predominantly diffusive vesicular motion. However, the generalized diffusion coefficient — reflected in the slope of the MSD curve — differed between treatments: MβCD- and CK666-treated cells exhibited shallower MSD curves, consistent with the reduced net displacement and velocity reported above. MSD values were compared statistically across conditions at a fixed lag of 25 frames (Figure 3F, G, ∼3.8 minutes), and only vesicles in MβCD-treated cells showed a significant reduction at this lag (Control = 997 ± 118 μm², MβCD = 475 ± 83 μm² [p = 0.0019]; all other conditions p > 0.34) (Figure 3H). Although CK666 treatment produced a visually shallower MSD curve, this did not reach statistical significance at the fixed lag, suggesting a more modest effect on spatial exploration.

Across all conditions, mean α values remained at 1 or below, indicating predominantly sub-diffusive vesicular motion. In control cells, α values of ∼0.8–1.0 indicated motion near the Brownian diffusion threshold, with mild subdiffusive character. MβCD treatment significantly reduced α relative to control (Control = 0.843 ± 0.031 vs. MβCD = 0.638 ± 0.039; p = 0.0024), reflecting a marked shift toward more confined sub-diffusive motion; no other condition differed significantly (Figure 3I). Notably, α ≈ 0.64 is consistent with motion in a viscoelastic or geometrically confined environment, suggesting that cholesterol depletion may alter the physical milieu through which vesicles navigate and/or modify vesicle membrane properties that govern cytoskeletal engagement. Together, the convergent reduction in net displacement, average velocity, MSD, and diffusion exponent under MβCD treatment provides consistent evidence that acute cholesterol depletion specifically restricts the spatial exploration of endo-lysosomal vesicles. Mean turning angles were distributed around 90° across most conditions, with the full range spanning 50°–140° (Figure 3J, K, L), consistent with predominantly uncorrelated angular steps and low directional persistence in control cells. Among cholesterol perturbations, U18666A treatment produced a significant shift in the turning angle distribution toward lower values (peak: 20°–60°), indicating a marked increase in directional persistence and a transition toward more directed vesicular motion relative to control (p = 0.020), which is notable given the absence of corresponding changes in net displacement or straightness index, suggesting that increased directionality under U18666A does not translate into greater net spatial exploration. This effect also contrasts with MβCD treatment, which did not alter the turning angle distribution (p > 0.999), suggesting that directional control of vesicle motility is more sensitive to intracellular cholesterol redistribution among compartments than to membrane cholesterol depletion per se. Among actin perturbations, no condition differed significantly from control in mean turning angle (CK666, SMIFH2, WASP KO: all p > 0.999); however, WASP KO and CK666 showed non-significant trends toward lower turning angles, qualitatively resembling but weaker than the U18666A effect, in contrast to SMIFH2 and control (Figure 3J, K, L). Together, these data suggest that intracellular cholesterol redistribution, but not membrane cholesterol depletion or actin perturbation, promotes a shift toward more directionally persistent vesicular motion.

Straightness index values across all conditions ranged from 0 to 0.5, though values were concentrated in the 0.11–0.20 range for most conditions, indicating predominantly tortuous, non-linear trajectories. MβCD treatment significantly reduced the straightness index relative to control (p = 0.019), consistent with increased path tortuosity and reduced directional persistence following acute cholesterol depletion; no other condition differed significantly (Figure 3M). This reduction in straightness index, taken together with the convergent reductions in net displacement, average velocity, MSD, and diffusion exponent under MβCD treatment, establishes acute cholesterol depletion as the dominant perturbation affecting vesicular motility in CTLs prior to degranulation.

### Cholesterol perturbation differentially regulates exocytosis and granzyme B release

Having established that membrane cholesterol homeostasis governs pre-degranulation vesicular dynamics, we next asked whether these motility changes are accompanied by functional impairment of vesicle release and degranulation (Figure 4A). We first confirmed the effects of MβCD and U18666A on cellular cholesterol levels using filipin staining (Figure 4B, C) (Chung et al. 2018; Keller and Simons 1998). MβCD treatment (0.5 mM, 60 min) significantly reduced whole-cell filipin fluorescence intensity, with a visually distinct reduction relative to the DMSO (vehicle) control (mean difference: 226.6 ± 12.78; p < 0.0001), confirming effective membrane cholesterol depletion. U18666A treatment (1 μM, 16 h) significantly altered filipin fluorescence distribution (mean difference: −295.7 ± 41.04;p < 0.0001), with increased intracellular signal, consistent with blockade of lysosomal cholesterol export and consequent intracellular cholesterol accumulation (Figure 4B, C). Together, these data confirm that MβCD and U18666A produce distinct and opposing perturbations to cholesterol distribution, validating their use as tools for investigating the role of cholesterol in vesicular dynamics and degranulation.

**Figure 4:**
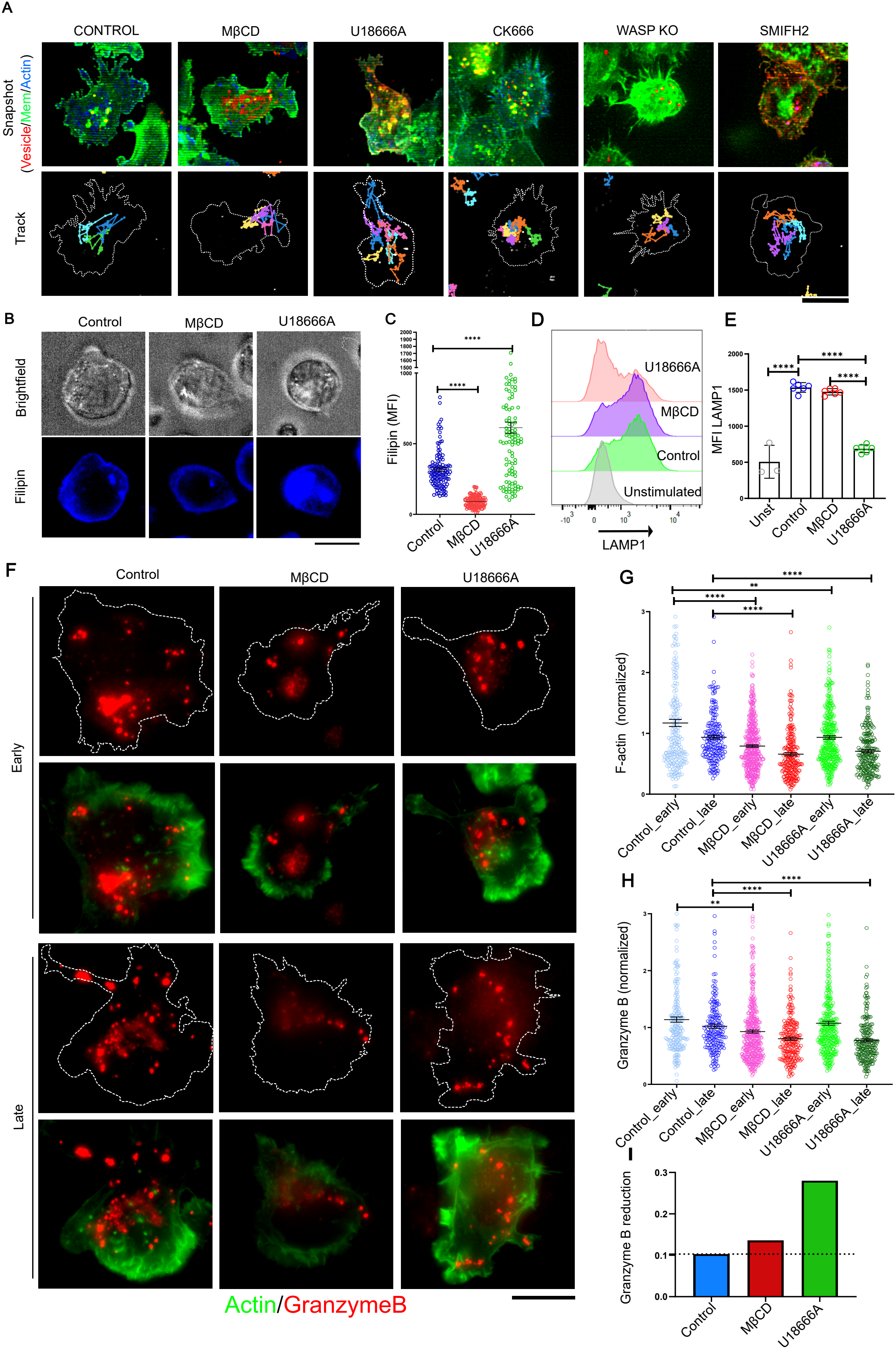
Validation of cholesterol perturbation and assessment of CTL degranulation. (A) Representative snapshots of LLSM images for control, actin-perturbed, and cholesterol-perturbed conditions, with their corresponding vesicle tracking trajectories. Each track is colour-coded for identification, and the representative images are pseudocoloured with red (vesicles), green (membrane), and blue (actin). Scale bar = 10 µm. (B) Representative brightfield and filipin-stained images of Control, MβCD-treated, and U18666A-treated CTLs. Filipin staining was used to visualize cellular cholesterol levels and distribution following pharmacological perturbation. Scale bar = 10 µm. (C) Quantification of filipin fluorescence intensity (mean gray value) following cholesterol perturbations. Statistical significance was determined using the Brown-Forsythe ANOVA test. n>150, **** p-value < 0.0001); Data is represented as Mean ± SEM. (D) Representative flow cytometry histograms showing CD107a/LAMP1 surface dynamics in untreated and cholesterol-perturbed CTLs before and after activation. (E) Quantification of surface CD107a/LAMP1 dynamics following activation. Statistical significance was determined using one-way ANOVA with Tukey’s multiple-comparison test; **** p-value<0.0001; N=2. Data are represented as Mean ± SEM. (F) Representative images showing maximum intensity projections of Granzyme B (red) and Actin (green, Phalloidin Alexa 488) staining of CTL synapses at early (15 min) and late (30 min) time points in control, MβCD-treated, and U18666A-treated conditions. Epifluorescence microscope at 100X magnification; Scale Bar = 10 µm. Comparison of normalized integrated density of (G) F-actin and (H) Granzyme B for CTLs forming synapses at early and late time points in control, MβCD-treated, and U18666A-treated conditions. n>140 cells, N=2. Statistical significance was determined using the Brown-Forsythe ANOVA test; * p-value < 0.05; ** p-value < 0.01; *** p-value < 0.001 and **** p-value < 0.0001. Data are represented as the ratio of the mean value of late/mean value of early synapses per condition. (I) Fraction reduction in Granzyme B signal, which is a readout of the extent of degranulation, was plotted by dividing late/early granzyme intensity and subtracting the ratio from 1.

Degranulation was assessed using surface LAMP1 (CD107a) as a marker of endo-lysosomal exocytosis. CD3/CD28 stimulation for 6 hours significantly increased surface LAMP1 relative to unstimulated cells (mean difference: 1028 ± 66.46; p < 0.0001), confirming successful induction of degranulation. MβCD treatment did not significantly affect surface LAMP1 relative to the stimulated control (mean difference: 59.67 ± 54.26; p = 0.695), indicating that acute membrane cholesterol depletion — despite profoundly restricting vesicle spatial exploration and diffusive character — does not impair bulk exocytosis (Figure 4D, E). This finding contrasts with the cholesterol sensitivity of exocytosis reported in neuroendocrine and secretory cells (S.-T. Yang et al. 2016a), suggesting that CTLs, despite broadly sharing homology in exocytic machinery (Chang et al. 2023), may regulate vesicle fusion through distinct functional mechanisms. This dissociation between vesicle motility and exocytosis suggests that the motility changes induced by MβCD are not sufficient to block vesicle fusion at the plasma membrane. By contrast, U18666A-treated cells showed a significant reduction in surface LAMP1 following stimulation (mean difference: −848.7 ± 54.3; p < 0.0001; Figure 4D, E), indicating impaired degranulation. Given that U18666A left most vesicle motility parameters intact (except for increased directional persistence), this degranulation defect likely reflects impaired vesicle fusion rather than a failure of vesicle trafficking, consistent with intracellular cholesterol accumulation in lysosome-related organelles altering the physicochemical conditions required for productive vesicle-plasma membrane fusion (S.-T. Yang et al. 2016b). Together, these findings suggest that membrane cholesterol homeostasis differentially regulates vesicular motility and vesicle fusion, with intracellular cholesterol redistribution specifically uncoupling these two processes.

To further examine whether changes in vesicle fusion correlate with granule content release, we synapsed CTLs on coverslips coated with CD3/CD28 antibodies and ICAM-1 for 15 minutes (early synapse) and 30 minutes (late synapse) and stained for intracellular granzyme B as a measure of retained cytotoxic cargo (Figure 4F, H). Control cells showed a progressive decrease in whole-cell granzyme B signal from early to late synapse (normalized mean difference: −0.117 ± 0.06), consistent with granzyme B release during synapse maturation. MβCD-treated cells showed a significantly greater decrease in granzyme B signal at both timepoints relative to control (early: −0.211 ± 0.05, p = 0.0013; late: −0.220 ± 0.05, p < 0.0001), indicating enhanced rather than impaired granzyme B release — a surprising finding given the absence of a significant MβCD effect on surface LAMP1, which is discussed further below. U18666A-treated cells did not differ significantly from control at the early synapse (normalized mean difference: −0.064 ± 0.05, p = 0.879) but showed significantly greater granzyme B loss at the late synapse (−0.248 ± 0.05, p < 0.0001). This temporal pattern — where U18666A impairs LAMP1-based exocytosis at 6 hours yet granzyme B differences emerge only at the late synapse timepoint — suggests that cargo release and vesicle fusion events are temporally offset under conditions of intracellular cholesterol accumulation, and that the degranulation defect may become functionally apparent only over extended stimulation periods. When expressed as the fractional change in granzyme B signal between early and late timepoints — a measure of the extent of degranulation over time — both MβCD and U18666A showed greater signal loss than control (control: 0.10; MβCD: 0.14; U18666A: 0.28), with U18666A producing the larger reduction (Figure 4I). The contrasting effects of MβCD and U18666A on granzyme B dynamics further support the conclusion that membrane cholesterol depletion and intracellular cholesterol accumulation engage distinct mechanisms to influence cytotoxic granule behavior.

Since actin remodeling at the IS is known to be spatially and temporally coordinated with cytotoxic granule secretion, we next examined whether cholesterol perturbations also altered actin dynamics at the IS. F-actin signal dynamics showed a broadly similar but not identical pattern to granzyme B across conditions (Figure 4F, G). Control cells showed a progressive decline in F-actin signal from early to late synapse (normalized mean difference: −0.236 ± 0.07), consistent with actin remodeling during IS maturation. MβCD-treated cells showed a steeper actin decline at both timepoints relative to control (early: −0.380 ± 0.06, p < 0.0001; late: −0.277 ± 0.04, p < 0.0001), with the effect more pronounced at the early synapse, suggesting that membrane cholesterol depletion accelerates early actin remodeling at the IS. U18666A-treated cells showed significant actin reductions at both timepoints (early: −0.237 ± 0.06, p = 0.004; late: −0.229 ± 0.04, p < 0.0001). Notably, U18666A produced significant actin changes at the early synapse despite no corresponding change in granzyme B signal at that timepoint, suggesting that actin remodeling and cytotoxic cargo release may be temporally dissociable under conditions of intracellular cholesterol accumulation. Together, these data indicate that cholesterol perturbation alters both actin cytoskeletal dynamics and granzyme B release at the IS, but that the temporal coupling between these two processes depends on the nature of the cholesterol perturbation.

Taken together, these findings establish membrane cholesterol homeostasis as a regulator of both vesicular motility and degranulation in CTLs. MβCD-mediated membrane cholesterol depletion restricted vesicle spatial exploration, reduced net displacement, velocity, and diffusion exponent, and enhanced granzyme B release — suggesting that membrane cholesterol normally acts as a partial brake on vesicle fusion propensity. By contrast, U18666A-mediated lysosomal cholesterol accumulation impaired vesicle fusion and cargo release without substantially altering vesicle speed, indicating that vesicle membrane cholesterol composition governs fusion competence independently of motility. These findings also identify subcellular cholesterol distribution as a parameter that differentially regulates bulk vesicle exocytosis and degranulation in CTLs, providing mechanistic insight into how membrane lipid composition may shape cytotoxic granule behavior before degranulation.

## Discussion

Here, we used lattice light-sheet microscopy to characterize the vesicular motility program of activated CTLs at single-vesicle resolution and to determine how perturbations of actin cytoskeletal integrity and membrane cholesterol homeostasis alter pre-degranulation vesicle dynamics and cytotoxic effector granule release. Our findings reveal that CTL vesicles follow a predominantly diffusive, size-independent motility program that is robust to actin perturbation but sensitive to membrane cholesterol status, and that membrane cholesterol homeostasis differentially regulates vesicle motility and fusion competence.

The predominantly diffusive character of CTL vesicle motion, evidenced by MSD exponents near 1, turning angles centered around 90°, and low straightness index values, appears surprising given the well-established role of microtubule-based motor transport in cytotoxic granule delivery (Kabanova et al. 2018; Jane C. Stinchcombe et al. 2006). However, given the emerging evidence that cargo motion across intersecting cytoskeletal networks can exhibit complex angular and translational dynamics, where cargos paused at microtubule intersections can undergo pronounced rotational fluctuations before selecting a path, this may be reflective of aggregate motility statistics that appear diffusive rather than strictly directed (Gao et al. 2018). The decoupling of vesicle speed from vesicle size could also be explained by the possibility that vesicle motility in CTLs is not governed by passive biophysical constraints alone but is actively regulated by molecular machineries or subcellular microenvironments that override the size-dependent drag forces that would otherwise dominate in a purely passive system. Nevertheless, CTL vesicle motility is a robust cell-intrinsic program maintained across a wide range of vesicle sizes and intracellular locations, consistent with a robust and stereotyped trafficking program rather than stochastic diffusion.

Among cell-intrinsic regulators of vesicle mobility, both actin and cholesterol content merit consideration as strong candidates for investigation (see ‘Introduction’), and we addressed them using targeted pharmacological perturbations. When investigating the involvement of actin dynamics in vesicle mobility and exocytosis, we found the robustness of vesicle motility to actin perturbations, including the inhibition of both Arp2/3-mediated branched actin nucleation and formin-dependent linear actin assembly (Nolen et al. 2009; Rizvi et al. 2009), as well as WASP knockout, suggesting that the cortical actin network may not play a primary role in governing pre-degranulation vesicle transport in CTLs under stimulatory conditions. This is consistent with data where actin functions dominantly in synapse plane organization and in the final phase of granule secretion (Ritter et al. 2013; Ritter et al. 2015; Ritter et al. 2017). The marginally lower turning angles observed under CK666 and WASP KO conditions nevertheless suggest that branched actin networks may impose a subtle directional constraint on vesicle motion, possibly through steric interactions between vesicles and the actin meshwork (Brown et al. 2011; Rak et al. 2011). Therefore, branched cortical actin architectures play a somewhat limited role in guiding pre-degranulation vesicle directionality.

While examining the role of membrane cholesterol in vesicle motility, we find that vesicle motility is highly sensitive to MβCD-mediated depletion of membrane cholesterol. Acute cholesterol depletion significantly reduced vesicle net displacement, velocity, MSD, and diffusion exponent, indicating a shift towards a more confined sub-diffusive motion without globally suppressing vesicle movement. This is consistent with cholesterol’s well-established role in maintaining membrane fluidity and lipid raft organization, both of which influence the mechanical properties of vesicle membranes and their interactions with motor proteins and cytoskeletal tracks (Simons and Vaz 2004; Pathan-Chhatbar et al. 2021; Yang et al. 2016; Larbi et al. 2004). Reduced membrane cholesterol may stiffen vesicle membranes, impair motor protein association, or impair membrane-cytoskeletal signaling, mainly through F-actin, resulting in increased membrane-adjacent cortical stiffness (Lei et al. 2021; Sun et al. 2007) and therefore might alter the biophysical properties of the cytoplasmic environment (Lang et al. 2000), through which vesicles navigate, any of which could produce the confined sub-diffusive motility signature we observe. Interestingly, our observations also indicate that if MβCD-mediated vesicular sub-diffusive restriction is mediated by F-actin, it might involve Arp2/3-independent architectures, as evidenced by WASP KO or CK666 observations. Distinguishing between these mechanisms will require future experiments directly measuring vesicle membrane properties, motor occupancy, and distinct cytoskeletal architectures under cholesterol-depleted conditions, assays that are beyond the scope of this study.

The dissociation between vesicle motility and fusion under the two cholesterol perturbation conditions points to selective roles for membrane cholesterol during degranulation. Acute MβCD-mediated plasma membrane cholesterol depletion restricted bulk vesicle motility while enhancing granzyme B release, suggesting that steady-state plasma membrane cholesterol normally acts as a restraint limiting premature vesicle–plasma membrane fusion. This dual phenotype is consistent with findings that acute cholesterol extraction from the plasma membrane induces Rho-mediated cortical F-actin reorganization, increasing subcortical stiffness that constrains vesicle mobility, while simultaneously triggering exocytic fusion of pre-docked peripheral lysosomes (Bárbara Hissa et al. 2012; Barbara Hissa et al. 2013). By contrast, U18666A-mediated NPC1 inhibition and intra-lysosomal cholesterol accumulation (Lu et al. 2015) impaired vesicle fusion and cargo release without substantially altering vesicle motility, indicating that the sterol composition and fusion competence of the granule membrane itself, rather than cytoskeletal transport to the cortex, can be the determinant of exocytosis. Indeed, lysosomes and lysosome-related organelles require tightly regulated membrane lipid homeostasis for productive SNARE assembly and fusion at the plasma membrane. In lysosomal storage disorders, excess endo-lysosomal cholesterol disrupts the localization and function of the lysosomal v-SNARE VAMP7 (while sparing the plasma membrane t-SNARE SNAP23), thereby impairing trans-SNARE complex formation and inhibiting lysosomal exocytosis <u>( Samie and Xu 2014)</u>.

The contrasting effects of MβCD and U18666A on exocytosis and degranulation highlight two possibilities. First, it is not only cholesterol levels per se, but also their subcellular distribution and membrane context, that govern cytotoxic effector function. Second, cholesterol levels have differential effects on subclasses of vesicles and thereby on bulk versus lytic granule release. These distinctions have important implications for understanding how CTL function is regulated in physiological and pathological contexts where cholesterol metabolism is perturbed — including tumor microenvironments, where altered lipid metabolism is increasingly recognized as a determinant of T cell dysfunction (W. Yang et al. 2016b; Ma et al. 2019). Our findings suggest that the mechanism through which cholesterol influences CTL function extends beyond TCR signaling and receptor clustering (Pathan-Chhatbar et al. 2021; W. Yang et al. 2016b) to encompass the biophysical regulation of the vesicle trafficking and fusion machinery. Future work would address whether the motility-fusion uncoupling identified here operates at the immunological synapse under cell-cell conjugate conditions, and whether restoring cholesterol homeostasis in metabolically dysregulated CTLs can modulate both vesicle dynamics and cytotoxic function.

## Methods

### Primary CD8^+^ T Cell Isolation and CTL generation

All animal handling and experiments were performed in compliance with ethical guidelines and clearance from the Institutional Animal Ethics Committee (IAEC) and Institutional Biosafety Committee (IBSC). Primary CD8^+^ T cells were isolated from the spleen and peripheral lymph nodes of C57BL/6 mice. Organs were mechanically dissociated, passed through a 40-µm cell strainer, and centrifuged at 600 × g for 5 min at 4 °C. Following RBC lysis using 1× RBC lysis buffer for 7 min on ice, CD8^+^ T cells were subsequently purified from the enriched T-cell population using Dynabeads™ Untouched™ Mouse CD8 Cells Kit (Invitrogen™, #11417D) as per the manufacturer’s instructions. The cells were incubated with the antibody cocktail and normal rat serum for 20 min on ice, followed by incubation with depletion Dynabeads for 15 min at room temperature. Bead-bound cells were removed magnetically, and untouched CD8^+^ T cells were collected. CD8^+^ T cells were washed and resuspended in RPMI-1640 medium (Gibco, #11875093) supplemented with 10% Fetal Bovine Serum (Gibco, #A5256701), 1% Penicillin-Streptomycin (Gibco, #A5873601) and 1% Sodium Pyruvate (Gibco, #11360070).

Cytotoxic T lymphocytes (CTLs) were generated from purified mouse CD8+ T cells. The CD8+ cells were plated in 24-well plates that had been pre-coated with anti-CD3 (0.5 µg/ml; BioXcell) and anti-CD28 (5 µg/ml; BioXcell) and cultured in complete RPMI 1640 medium (RPMI 1640 supplemented with 1% MEM non-essential amino acids, 1 mM sodium pyruvate, 50 μM 2-mercaptoethanol, 1% insulin-transferrin-selenium supplement, and 10% fetal bovine serum). This medium was further supplemented with IL-7 (PeproTech) at 10 ng/ml and IL-2 at 10 U/ml. Two days later, the cells were moved to uncoated plates at 1 × 10⁶ cells/ml in complete RPMI containing 100 ng/ml IL-21 (PeproTech). CTLs were harvested on day 5 and used for downstream experiments. Cells were subsequently maintained in complete RPMI-1640 supplemented with 10 U/ml of IL-2 (PeproTech).

### Image Acquisition and Processing

CTLs expressing LifeAct-GFP <u>(Riedl et al. 2008)</u> and Membrane TdTomato (ROSAmT/mG) were imaged using lattice light sheet microscopy at the Advanced Imaging Center (AIC) at the Howard Hughes Medical Institute Janelia Research Campus, as described previously <u>(Kumari et al. 2020)</u>. CTLs were pulsed with LysoTracker Red for 30 min, washed, and pipetted onto a 5 mm round glass coverslip that was plasma-treated and then coated with anti-CD3 (145-2C11) (BioXcell, #BE0001-1) and ICAM1 extracellular domain (ICAM1-6XHis). Cell-coverslip conjugates were immediately transferred to an imaging chamber bathed with phenol red-free Xvivo 20 culture medium (Lonza) at 37° C. All the treatments SMIFH2, CK666, U18666A, and MβCD were done just prior to imaging by adding inhibitor stock solutions to the imaging solution in the imaging chamber. For the WASP knockout condition, imaging was performed on cells derived from WASP-KO LifeAct-GFP TdTomato Membrane transgenic mice. For imaging, LifeAct-GFP and LysoTracker-Deep Red (Invitrogen, #L12492) were excited at 488 and 642 nm, respectively, to visualize the actin cytoskeleton and vesicular/endo-lysosomal compartments. Illumination was performed using lattice light sheets through an excitation objective (Special Optics, 0.65 NA, 3.74-mm WD), and fluorescence was collected using a detection objective (Nikon, CFI Apo LWD 25XW, 1.1 NA) and recorded using a sCMOS camera (Hamamatsu Orca Flash 4.0 v2) (Kumari et al. 2020a).

The data obtained were de-skewed as previously described (Chen et al. 2014) and deconvolved using the Richardson-Lucy algorithm (Richardson 1972; Lucy 1974). These 3D images were then processed in Fiji (ImageJ) to generate 2D Maximum Intensity Projections (MIPs). The frame interval was 9180 milliseconds (9.18 seconds), and most conditions were imaged for up to 7 minutes. MIPs from channel 642 nm, which were stained for endo-lysosomes, were used for individual vesicle tracking. These images were threshold-adjusted and converted to 8-bit. Figure (1B)

### Vesicular tracking using MATLAB

Image sequences were analyzed using custom MATLAB scripts that implemented the Crocker-Grier particle-tracking algorithm (Crocker and Grier 1996) to track individual vesicles. The MATLAB implementation was adapted from the publicly available repository developed by Daniel Blair and Eric Dufresne (https://site.physics.georgetown.edu/matlab/). This involved stringent distinct vesicle (“particle”) detection, building a position list of detected particles, and then linking them frame by frame to create tracks. (Figure 1B)

Important functions for particle detection were ‘bpass’, ‘pkfnd’, and ‘cntrd’. ‘bpass’ is a band-pass filter that removes noise in images before locating the particles. ‘pkfnd’ identifies and locates a particle in a frame, based on locating the brightest pixel using an intensity threshold and the approximate diameter of the particle provided by the user. ‘cntrd’ refines particle positions to subpixel accuracy by calculating the intensity-weighted centroid within a defined region around each detected peak. This is followed by creating a position list (‘pos_lst’) containing the particle positions and timestamps for each frame. Particles are then linked frame by frame using the following additional parameter functions that were defined for customized tracking. ‘max disp’ defines the maximum displacement allowed for the particle between frames. ‘param.mem’ is a memory function that defines how many frames the particles can disappear for and still reconnect to the existing track. ‘param.dim’ defines whether you are performing 2D or 3D tracking. ‘param.good’ defines the minimum tracking length (the tracking performed utilized 25 frames in all instances).

Tracking results were exported to Microsoft Excel for statistical analysis. Color-coded trajectory overlays and time-resolved tracking movies were generated in MATLAB to visually validate tracking performance. All analyses were performed using consistent parameter settings across different conditions.

### Basic motility parameter calculations

Basic motility parameters were calculated for each tracked vesicle using custom MATLAB code. For a particle position: r(t) = (x(t), y(t))

Frame-to-frame displacement vectors were calculated as:

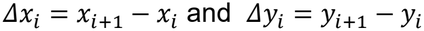

Step length (d_i_) was calculated as:

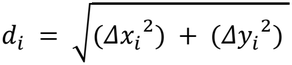

Total distance (L) was computed as the cumulative sum of step lengths:

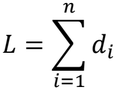

Net displacement (D) was calculated as:

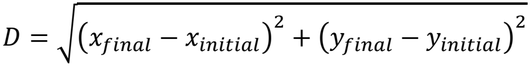

Instantaneous speed (v_i_) for each frame interval was calculated as:

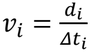

where *Δt* is the time interval between two consecutive frames

Average speed for each track was calculated as:

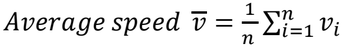

where n is the number of frame-to-frame intervals in the track

The x- and y-components of the instantaneous velocity were calculated as:

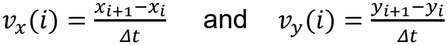

For a track with n steps, the mean velocity components along the x and y axes were calculated as:

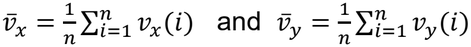

The magnitude of the average velocity was calculated as:

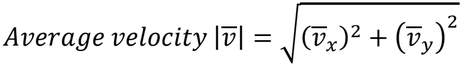

(Figure 2A-I)

All calculated parameters were exported to Microsoft Excel and plotted in GraphPad Prism.

### Diffusion Analysis

Mean squared displacement (MSD) measures the average squared displacement of a particle over time and provides information about its mobility at different timescales, allowing discrimination between diffusive, confined, or directed motion (Saxton and Jacobson 1997).

For each trajectory, the MSD was calculated as:

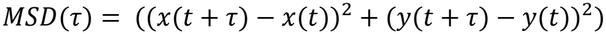

where τ represents the time lag (in this case, frames) and angle brackets denote averaging over all possible time points within a trajectory (Qian et al. 1991).

Further, MSD at a fixed time lag of 25 frames (229.5 secs or 3.8 min) was measured, providing a snapshot of how far the vesicles typically move over that timescale.

To understand the mode of motion, MSD curves were fitted to the anomalous diffusion model. According to the generalized MSD laws, most intracellular motion is described by a power-law relationship:

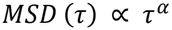

where D is the diffusion coefficient, and α is the diffusion exponent. Fitting this on a logarithmic scale, we obtain:

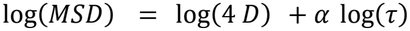

The diffusion exponent α was derived from the slope of the linear regression, and D was calculated from the intercept (Kepten et al. 2015). (Figure 2 A-II).

### Persistence and Straightness Index analysis

Persistence is defined as the memory of the direction of motion, often quantified by the correlation between consecutive velocity vectors. Thus, the turning angle, defined as the directional change between consecutive displacement vectors, was used to quantify granule persistence. This analysis framework follows previously established approaches for characterizing motility persistence (Pallavicini et al. 2010).

For each trajectory, displacement vectors were defined as follows. The turning angle between successive vectors was calculated using the dot product (expressed in degrees):

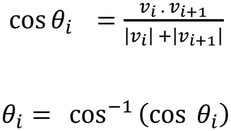

The straightness index was calculated as (Beltman et al. 2009):

(Figure 2A-III)

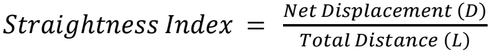

### Area of the vesicles

The area of the vesicles was quantified using MATLAB code. For each tracked vesicle, a local region centered on its centroid was extracted. An intensity threshold was used to segment the area of the vesicles, followed by further filtering to remove background noise and fill holes. These were saved as binary masks, which could be used to extract the ROI zip file for further analysis in Fiji (ImageJ). Each binary mask was carefully corrected manually in Fiji (ImageJ) to address inconsistencies in area measurements. For each tracked vesicle, the measured area was normalized to the initial area. The normalized area was then plotted over time for each condition. To assess the relation between the area of the vesicle and speed, Pearson’s correlation coefficient (r) was calculated.

Pearson’s correlation coefficient (r) is measured as:

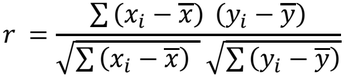

Where, *x*_i_ = each area value, *y*_i_ each speed value, *x̄* mean area, and *ȳ* mean speed.

### Filipin Staining

Activated CD8⁺ T cells were treated with MβCD (0.5 mM, 1 hour) or U18666A (1 µM, 16 hours), with untreated cells used as controls. Cells were seeded at 0.1 × 10⁶ cells/60 µL in PDL-coated 18-well chamber slides and allowed to attach for 5–10 min at 37° C. Cells were fixed with 3.7% paraformaldehyde for 20 min at room temperature, washed with PBS, and stained with Filipin III (Sigma Aldrich #F9765) (50 µg/mL in PBS) for 1 h at room temperature in the dark. Following three PBS washes, images were acquired immediately at 100 X magnification under widefield illumination on an Olympus epifluorescence microscope IX83.

Cell ROIs were generated from bright-field images using Cellpose. Z-stacks were sum-projected in Fiji (ImageJ), and the mean gray value was measured for each ROI following linear background subtraction.

### CTL degranulation assay

CTLs were pre-treated with MβCD (0.5 mM, 1 hour) and U18666A (1 µM, 16 h), with untreated cells used as controls. Cells were then reactivated with 5 µg/ml of biotinylated anti-2C11)CD3 (145-2C11) (BioXcell, #BE0001-1), 5 µg/ml of streptavidin and 5 µg/ml of CD28 (D665) (BioXcell, #BE0328) 0.3 × 10⁶ cells in 100 µL per well in the presence of 2 µg/ml PE-conjugated anti-LAMP1 antibody (eBioscience # 12-1071-83) and incubated for 1 h at 37° C. A protein transport inhibitor cocktail (eBioscience #00-4980-03) (Monesin/Brefeldin) was subsequently added, and cells were incubated for an additional 5 h at 37° C. Cells were washed and stained with Live/Dead-nearIR viability dye (Invitrogen #L10119) (1:1000 in PBS) for 20 min on ice. Cells were then fixed with 3.7% PFA for 20 min at room temperature, washed twice with PBS, and resuspended in flow buffer (1× PBS, 1% BSA w/v, 1 mM EDTA). Samples were stored at 4° C until analysis.

Flow cytometry was performed on the samples using a Beckman Coulter CytoFLEX LX flow cytometer, and the analysis was performed using BD FlowJo v10 software. Initial gating was performed to remove debris using SSC-A and FSC-A plots; further gating was performed to identify single cells using FSC-A and FSC-H plots. Live cells were selected by excluding cells positive for the live-dead dye. Degranulation in these cells was assessed by LAMP1 expression, as indicated by PE-positive staining. The median fluorescence intensity values were plotted in GraphPad Prism, and statistical analysis was performed using one-way ANOVA.

For microscopic analysis, CTLs were synapsed for 15 min and 30 min on 5 µg/ml of anti-CD3 (145-2C11) (BioXcell, #BE0001-1), 5 µg/ml of CD28 (D665) (BioXcell, #BE0328) and 2 µg/ml ICAM-1-coated coverslip. The cells were fixed with 4% PFA in PHEM buffer for 20 minutes and permeabilized using 0.1% Triton X-100 for 3 minutes. The cells were then stained for APC-Granzyme B (BioLegend #515405) and Phalloidin Alexa Fluor 488 (Life Technologies, #12379) for 2 hours at room temperature. The cells were washed and observed at 100X magnification under widefield illumination on an Olympus epifluorescence microscope IX83. Z-stacks were acquired at 0.26 µm resolution for whole cells, and the maximum intensity projections were used for measurements of fluorescence intensity by measuring integrated density of regions of interest in ImageJ. The integrated density measurements were performed on n>140 cells, pooled from three independent experiments using three different mice (N ≥ 2). The values were plotted on GraphPad Prism 8, and statistical analysis was performed using Brown-Forsythe one-way ANOVA with Welch’s Correction.

## Acknowledgements

We acknowledge Advanced Imaging Center at Janelia for LLSM imaging, Indian Institute of Science Central Animal Facility, Indian Institute of Science Biological Sciences Divisional imaging facility, Indian Institute of Science Divisional Flow Cytometry facility. SK would like to thank colleagues Samay Pande, Dipshikha Chakraborty, Ashesh Dhawale, and Balaji KN for infrastructural help, and India Alliance DBT-Wellcome Trust Intermediate Fellowship IA/I/23/1/506757 for financial support. AD is supported by a graduate fellowship from MOE, while PB is supported by a fellowship from the University Grants Commission.

## References

Automatic citation updates are disabled. To see the bibliography, click Refresh in the Zotero tab.

## Supplementary data

Supplementary Table 1. Summary of datasets used for single-particle tracking analysis.

The table summarizes the number of cells, vesicles tracked, and imaging fields analyzed for each experimental condition. The final column indicates the number of cells analyzed in each imaging field, with the numbers in parentheses representing the corresponding number of vesicles tracked per cell.

Supplementary Figure 1. Area dynamics of vesicles. (A-B) Area of control, actin-perturbed (A) and cholesterol-perturbed (B) tracked vesicles normalized to the initial area (A/A_0_) to compare area dynamics across conditions. Normalized areas of the tracks were averaged across all the time points and plotted to compare across conditions (The solid line represents the average normalized vesicle area over time for that condition, and the shaded region represents SEM). (C-F) Relationship between vesicle area and speed in SMIFH2 (B), WASP KO (C), CK666 (D), MβCD (E), and U18666A (F) conditions. Each point represents a tracked vesicle, and the dashed line represents the linear regression fit. The correlation between granule area and speed was assessed by Pearson correlation (SMIFH2 r = 0.3465, WASP KO r = 0.05906, CK666 r = 0.02278, MβCD r = 0.1663, U18666A r = −0.2881). (G) Heatmap for vesicle area dynamics. Vesicle area was normalized to the area measured at the first recorded time point for each track (A/A<u>₀).</u> Each row represents an individual granule track, and each column represents a time frame. The color scale represents normalized granule area, with values below 1 indicating a decrease in area relative to the initial measurement and values above 1 indicating an increase. A value of 1 indicates no change in area. The same color scale (0.5–2) was used across all conditions.

## Supplementary Videos

**Video 1** Movie representing LLSM live cell imaging of control cells (left) and corresponding detected vesicles (right), at a time resolution of 9.18 seconds and at a speed of 10 frames per second. The actin (LifeAct-GFP) is demarcated in green, the membrane (TdTomato-membrane) in yellow, and vesicles (LysoTracker) in red. Scale Bar = 10 µm.

**Video 2** Movie representing LLSM live cell imaging of MβCD-treated cells (left) and corresponding vesicle detection (right), at a time resolution of 9.18 seconds and at a speed of 10 frames per second. The actin (LifeAct-GFP) is demarcated in green, membrane (TdTomato-membrane) in yellow, and vesicles (LysoTracker) in red. Scale Bar = 10 µm.

**Video 3** Movie representing LLSM live cell imaging of U18666A-treated cells (left) and corresponding vesicle detection (right), at a time resolution of 9.18 seconds and at a speed of 10 frames per second. The actin (LifeAct-GFP) is demarcated in green, the membrane (TdTomato-membrane) in yellow, and vesicles (LysoTracker) in red. Scale Bar = 10µm.

**Video 4** Movie representing LLSM live cell imaging of CK666-treated cells (left) and corresponding vesicle detection (right), at a time resolution of 9.18 seconds and at a speed of 10 frames per second. The actin (LifeAct-GFP) is demarcated in green, the membrane (TdTomato-membrane) in yellow, and vesicles (LysoTracker) in red. Scale Bar = 10 µm.

**Video 5** Movie representing LLSM live cell imaging of SMIFH2-treated cells (left) and corresponding vesicle detection (right), at a time resolution of 9.18 seconds and at a speed of 10 frames per second. The actin (LifeAct-GFP) is demarcated in green, the membrane (TdTomato-membrane) in yellow, and vesicles (LysoTracker) in red. Scale Bar = 10µm.

**Video 6** Movie representing LLSM live cell imaging of WASP-KO cells (left) and corresponding vesicle detection (right), at a time resolution of 9.18 seconds and at a speed of 10 frames per second. The actin (LifeAct-GFP) is demarcated in green, the membrane (TdTomato-membrane) in yellow, and vesicles (LysoTracker) in red. Scale Bar = 10µm.

