## Supplementary figures and images for "Investigating vesicular dynamics in cytotoxic T lymphocytes using lattice-light sheet microscopy"

### Supp. Figure 1

#### Supplementary Figure 1

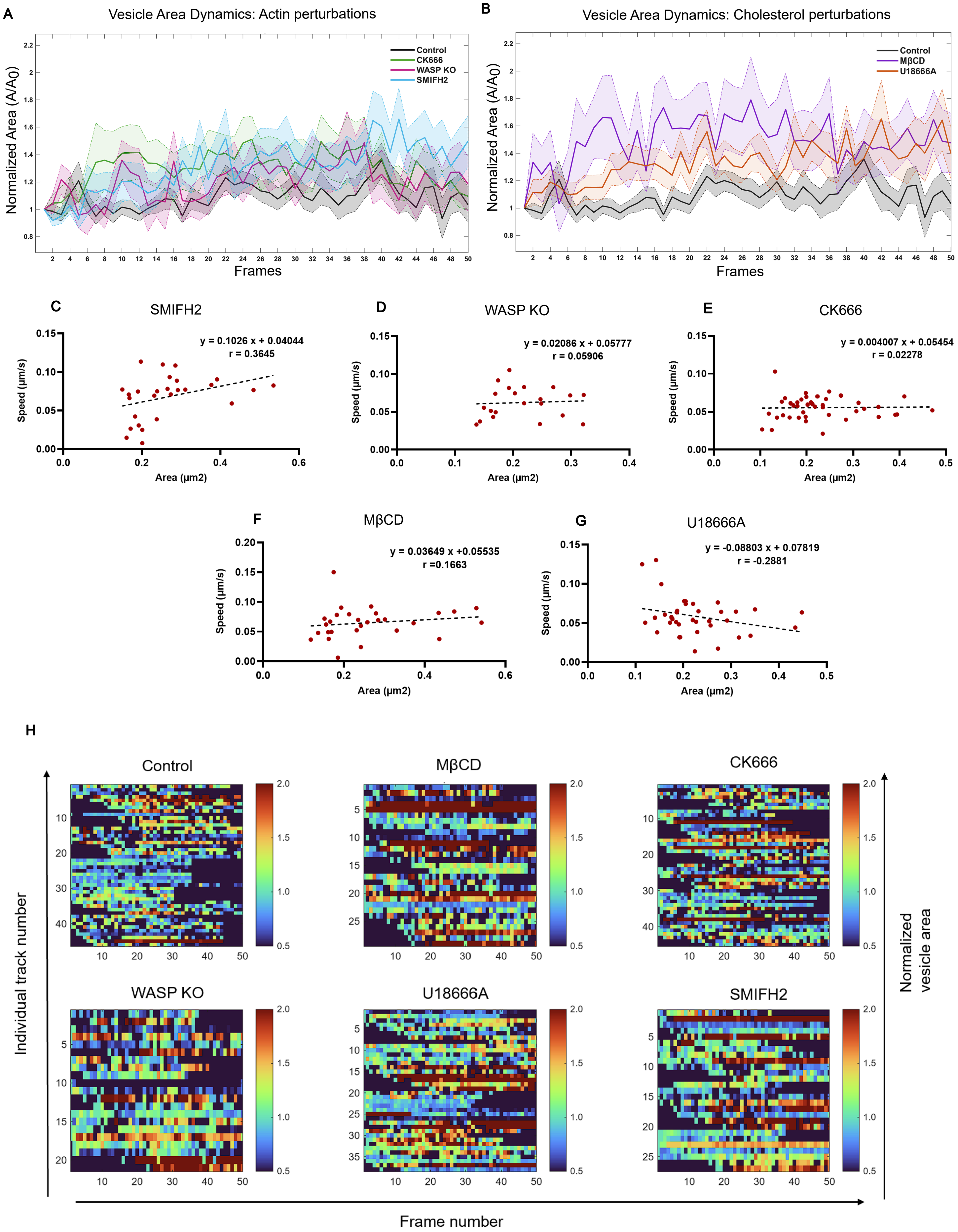
